# Insulin as a reference standard for amyloid fibrillation assays

**DOI:** 10.64898/2026.12.03.771215

**Authors:** Fernando de Sá Ribeiro, João Gabriel da Cruz e Silva, Luís Maurício T. R. Lima

**Affiliations:** Laboratório de Biotecnologia Farmacêutica (pbiotech), Faculdade de Farmácia, Universidade Federal do Rio de Janeiro, Rio de Janeiro, RJ, 21941-902, Brazil

**Author notes:** Corresponding author: Luís Maurício T. R. Lima, Laboratório de Biotecnologia Farmacêutica (pbiotech), Faculdade de Farmácia, Universidade Federal do Rio de Janeiro, Rio de Janeiro, RJ, 21941-902, Brazil.

**Keywords:** amyloid, RT-QuIC, insulin, reference material

## Abstract

Amyloid research worldwide relies on the investigation of a wide variety of proteins, constructs and mutants, assayed under disparate solution compositions, temperatures, pressures and instrument platforms. Besides molecular research, clinical diagnosis of amyloidopathies is also subject to these sources of variability. To date, there is no universal amyloid reference material allowing data comparability. The broad use of amyloid assays remains limited by incomplete analytical validation, and overcoming this limitation requires an internationally accessible reference material that enables data comparability, conducted in parallel with other amyloid fibrillation assays under investigation. Here we report the investigation of pharmaceutical-grade insulin -specifically the insulin analogue aspart (^B28Asp^human insulin) -as a globally accessible, sensitive, and reproducible candidate reference material for amyloid assays. Insulin fibrillation can be performed within a few hours both kinetically and in bulk, allowing monitoring of kinetic profiles and producing bulk amyloid material for various purposes. The advantages of global access to insulin and the ease of insulin fibrillation in regular laboratory facilities make this protein a strong candidate for a reference material in amyloid research. Rather than relying on proteins produced in-house or purchased from suppliers of highly variable quality, the use of pharmaceutical-grade insulin formulations is encouraged for their stability, affordability, high purity, worldwide availability, and ease of amyloid fibrillation under varying conditions using simple procedures and materials.

## 1. Introduction

Amyloidopathies – or amyloid proteopathies (or proteinopathies) – comprise a large group of diseases that can be found in humans and in wild and farming animals ^1–4^. Amyloid deposits can be found in varying biological matrices such as tissues (skin, brain), fluids (CSF, saliva, urine, blood), and nasal swabs ^5–7^. Transmissibility and cross-talk of amyloidopathies ^2,8,9^ pose additional risk for both health system and economic impact.

Amyloid can be characterized by colorimetric methods including Congo Red, thioflavin S (ThS), thioflavin T (ThT), both in histologic sections and in solution, by X-ray diffraction, electron microscopy, among others ^10–12^. Most direct amyloid detection methods present limited application due to low concentrations and biological specimens, or due to toxicological assays in cells or *in vivo*. The development of *in vitro* methods of *amyloid seed amplification assays* (SAA) ^13,14^ overcomes these limitations.

The seed amplification assay originally emerged after the observation that prion protein monomers can be converted to amyloid precursors and high molecular weight aggregates with amyloid properties under favorable conditions, such as constant vigorous shaking and/or sonication ^15–17^. A cyclic amplification assay using amyloid seeds and using sonication was developed (*protein misfolding cyclic amplification*, PMCA), allowing the conversion of excess native protein into larger amounts of amyloid material by the use of amyloid seed fragments and further detection ^16^. Another assay was further developed, named real-time quaking-induced conversion (RT-QuIC) ^14,18–23^, which uses biological specimens as seeds with native protein subjected to constant vigorous shaking with or without spheres (inert or glass), further optimized for real-time monitoring with the fluorescent amyloid probe Thioflavin-T (ThT). These seeding assays converged on a similar protocol, became routine in amyloid research, and have now received the consensus name, *amyloid seed amplification assay* (SAA) ^24,25^, as originally defined elsewhere ^21^.

Extensive development of SAA has been performed in varying amyloid pathologies and using material from dissimilar biological matrices such as CSF, brain, and skin, and by cross-validation with other methods such as immunohistochemistry. The use of SAA in molecular diagnostics (“disease”) and in subclinical monitoring of risk groups from minimally invasive approaches, years in advance of the first clinical manifestations of symptoms (“illness”), is highly expected ^26,27^. However, variations in instruments (equipment, detection sensitivity, lamp decay, shaking), buffer composition, interfaces (plastic, plates, sealing tapes), and environmental conditions (temperature, pressure) can cause inter- and intra-laboratory variability ^28–30^, affecting diagnostics. Current limitations in SAA include variability among equipment and the lack of a reference material as an amyloid standard. Developers of the PMCA assay and the commercial SAAmplify-ɑSYN test for α-Synuclein state that “it remains qualitative for CSF samples (and) limitation is the lack of a standard” ^31^. Further general standardization is also acknowledged by other groups ^32,33^

The use of RT-QuIC in the diagnosis of patients with suspected CJD has been shown to perform better than other biomarkers such as elevated 14-3-3 or total-tau (T-tau) protein levels, which provide better association with disease duration along with visual or cerebellar features and myoclonus evaluation ^34^. However, the recent discovery and clinical validation of RT-QuIC assays for the detection of prion in CSF in the diagnosis of probable CJD ^35,36^ use brain homogenate samples from patients with CJD as a reference material ^37^. The RT-QuIC assay for CJD has been adopted by the American ^38^ and the European ^39^ Centre for Disease Prevention and Control. The eCDC recommends the use of sCJD PrP^res^ from MM1-genotype brain as a control sample, obtained from a local neuropathology laboratory. Both institutions provide solutions for a positive amyloid control, although both raise concerns about standardization, reproducibility, shelf-life, ethics, high biohazard risk, and international availability. These data demonstrate the potential for the use of SAA in the diagnosis of amyloidosis, although this requires a safe and robust reference material internationally available as an analytical standard for quantification of amyloid fibrillation, analytical validation, and evaluation of instrument performance.

Ideally, a reference amyloid material should be a highly standardized polypeptide with well-known identity, purity, composition, and stability, with international accessibility. Additionally, an amyloid fibrillation assay should be reproducible among varying assay conditions, and useful in a vast kinetic range according to the time-range of each SAA.

Amyloid material can be formed from proteins and peptides under varying conditions, even from polypeptides unrelated to disease and from free amino acids ^40–49^. Amyloidogenesis of insulin has been known for almost one century ^50,51^. Insulin fibrillation at high temperature and acidic pH for one week generates uniform fibrils that could be solved by cryo-electron microscopy (cryoEM; PDB ID 8SBD) ^52^ and solid-state nuclear magnetic resonance (ssNMR; PDB ID [8RVT](https://www.rcsb.org/structure/8SBD)) ^53^, about 20 years after the first low-resolution models ^54^ based on the almost 80-year-old method of insulin fibrillation upon heating ^55^. Insulin fibrillation assay can also be performed in a multi-well plate and monitored by Thioflavin-T fluorescence ^58^. Insulin is an internationally standardized therapeutic molecule, with monographs in pharmacopeias including the International, United States, European, and Brazilian pharmacopeias. Commercial insulin derived from dissimilar biotechnological processes and sources (*E. coli*, *S. cerevisiae*, *P. pastoris*, semi-synthetic) and varying compositions shows high physico-chemical and structural identity ^56,57^. Insulin is highly stable at a broad range of temperatures, from 4 °C to 37 °C ^59^, without detectable subvisible particles up to one month after first use when stored in the original vial at cold or room temperature ^60^.

Here we report the amyloidogenic properties of a commercial insulin formulation and compare them with the fibrillation behaviour of two peptides associated with amyloid disease.

## 2. Material and Methods

### 2.1. Insulin

^B28^Asp-human insulin (aspart, NovoRapid) at 100 IU/mL (3.45 mg/mL) was purchased from local drugstores and kept refrigerated at all times until use. Insulin concentration/potency from major manufacturers has low variability between batches^61–65^, in agreement with the regulatory requirement of no less than 95.0% and no more than 105.0 % of the labeled amount demanded by the United States Pharmacopoeia and the Brazilian Pharmacopoeia.

Assays in this study were conducted with insulin within the expiration date and no longer than 30 days after first use, unless otherwise stated. Insulin was withdrawn from the original flask using new, sterile syringes as directed by the manufacturer. Human amylin (residues 1-37, C-terminally amidated, with the native intramolecular disulfide bond, >95% purity; stock prepared at 10 mg/mL DMSO) was purchased from GenScript (USA). All other reagents were of analytical grade.

### 2.2. α-Synuclein

α-Synuclein clone was obtained from Addgene for WT (Addgene #36046), and the protein was produced as reported elsewhere ^66^ with minor modifications.

The plasmid was transformed into *E. coli* BL21(DE3) cells. An overnight culture of the transformed *E. coli* BL21(DE3) cells was grown in LB supplemented with 100 µg/ml ampicillin at 37 °C. A 15 ml aliquot of this overnight culture was then transferred to 1 liter of LB medium containing 100 µg/ml ampicillin, and the culture was incubated at 37 °C until the optical density at 600 nm (OD600) reached between 0.8 and 1.0. Protein expression was induced by the addition of 1 mM IPTG, followed by incubation for 5 hours at 37 °C.

After induction, the bacterial cells were harvested by centrifugation at 6,000 rpm for 30 minutes at 4°C, and the resulting cell pellet was resuspended in water. The suspension was then frozen at -20 °C overnight. For cell lysis, the sample was boiled at 95 °C for 30 minutes, after which it was cooled on ice for 15 minutes. The lysate was subsequently clarified by centrifugation at 16,000 rpm for 45 minutes at 4 °C. The supernatant was filtered through a 0.22 µm membrane filter, and protein precipitation was performed using a saturated ammonium sulfate solution (4.3 M). The precipitated material was incubated on ice for 15 minutes and then subjected to centrifugation at 16,000 rpm for 45 minutes at 4 °C.

The pellet was resuspended in the ion exchange (IEX) buffer A (50 mM Tris-HCl, pH 8.0), and ion exchange chromatography was performed. The α-synuclein eluted with a major absorbance peak at 285 nm in 60% IEX buffer B (50 mM Tris-HCl, 800 mM NaCl, pH 8.0). The eluted fractions were concentrated and further purified using tangential flow filtration (Masterflex Easy-Load, model 07514-10). Initially, the sample was filtered through a 30 kDa cut-off membrane (Pelicon, cat # PXB030A50), and the filtrate was collected. The filtrate was concentrated by tangential flow filtration using a 5 kDa cut-off membrane (Pelicon, cat # PXC005C50). The retentate was monitored until a protein concentration of approximately 500 µM was achieved. The α-synuclein samples and purification fractions were analyzed by SDS-PAGE (**Fig. S1**). The concentrated α-synuclein protein was stored at -20 °C until use.

### 2.3. Kinetic amyloid fibrillation assay

Amyloid fibrillation assays were performed in 96-well, flat-bottom plates (black opaque plates, polypropylene, Corning, Cat# NY14831; polystyrene transparent, Kartell S.P.A. Cat #2620, all other measurements), with 200 µL total volume, and monitored by thioflavin T (ThT) fluorescence as reported ^10,58^. Protein was incubated at varying concentrations and varying buffers for broad pH coverage and ion effects, as indicated in the respective figures, in the presence of 30 µM ThT, with or without one glass sphere (3 mm) per well when indicated, and sealed with a transparent film (Crystal Clear Invisible Tape, Duck Brand, USA). Measurements were performed in two setups:

1. an H1 Synergy plate reader (BioTek, USA), with excitation at 440 nm and emission set at 480 nm, gain 60, top read, with readings every 3 min preceded by 10 seconds of shaking in a double orbital (490 rpm) at the indicated temperature.
2. a CLARIOstar Plus plate reader (BMG Labtech, Germany), with excitation at 440 nm and emission set at 480 nm, gain 20, top read, with readings every 6 min and shaking every 3 minutes for 10 seconds, double orbital (500 rpm).

### 2.4. Bulk amyloid production

Bulk fibrillation was performed in pharmacopoeia-grade saline (0.9% NaCl, sterile from drugstore) or sodium phosphate buffer (NaH2PO4, 50 mM, pH 7.0) at 50 µM or 5 µM insulin, in low protein binding polypropylene tubes (PP) (nominal capacity 1.5 mL) incubated in a thermomixer (Kasvi) at 37°C, under constant agitation (600 rpm) or static. The insulin amyloid fibrillation process was followed for 7 days and assessed externally by thioflavin T (ThT, 30 µM) binding, in a transparent 96-well plate, measuring fluorescence (em 480 nm, ex 440 nm, gain 60, top read), in an H1-Synergy plate reader (BioTek, USA).

### 2.5. Dynamic Light Scattering (DLS)

Particle size distribution measurements were performed on a DynaPro DLS (Wyatt, USA; LaBiME, FF, UFRJ) using a 45 µL quartz cuvette (Wyatt; Cat #WNQC-45-00) at 25 °C, in triplicate, with 10 accumulations per sample.

### 2.6. Circular Dichroism

Circular dichroism measurements were performed in a 1.00 mm quartz cuvette at 25 °C (Peltier-controlled) in a J-1500 spectropolarimeter (Jasco Inc, Japan; INBEB, UFRJ), at 100 nm/min, 0.2 nm step resolution, and 3 accumulations per spectrum. All spectra were corrected against the respective blank. Mean residue ellipticity was calculated using a mean residue weight of 114.2 g mol⁻¹, calculated by dividing the molecular mass of insulin aspart (5,825.54 Da) by its 51 amino acid residues. The final protein concentration was 5 μM (0.0291 mg mL⁻¹). Samples from 50 μM fibrillation assays were diluted ten-fold with the corresponding assay buffer before measurement. Mean residue ellipticity [Ɵ] was calculated as:

Mean residue ellipticity [Ɵ] (deg cm^2^ dmol^−1^) = (millidegrees × mean residue weight) / (pathlength in millimetres × concentration in mg/mL^−1^).

Spectra were limited to high tension (HT) voltage of less than 500 V (**Fig. S2**).

### 2.7. Transmission electron microscopy

Samples were prepared for TEM as follows. Aliquots from the kinetic assay (10 µL) were placed onto Parafilm, and Formvar-coated copper grids (300 mesh) were deposited onto the drop for five minutes and washed with 500-800 µL cold water. The excess water was drained onto filter paper, and the grids were negatively stained with uranyl acetate 2.0 % for about five minutes. The excess uranyl acetate was removed with cold water, and the remaining liquid was drained by lateral contact with filter paper. The grids were then dried in a desiccator. Images were acquired in an HT7800 TEM (Hitachi; UMA-3, CENABIO, UFRJ) operating at 100 kV.

## 3. Results

### 3.1. Concentration-dependence of thioflavin T (ThT) fluorescence

The concentration dependence of the ThT fluorescence response was first characterized in the absence of proteinaceous material. The serial dilution of pure Thioflavin T in the presence of an organic solvent used to enhance its fluorescence was assessed and showed a monotonic but non-linear dependence of fluorescence on ThT concentration over about two orders of magnitude, from 1 to 100 µM (**Fig. S3**. Transparent plates showed a small background signal compared to opaque plates at concentrations below 1 µM ThT (**Fig. S3**). These data indicate that the probe responds across the concentration range used in fibrillation assays; however, in the absence of fibrillated protein, the dynamic range is small, and the response is not strictly linear, so free ThT cannot serve as a fluorescence standard on its own. A search for a standard protein amyloid material and fibrillation process is thus desirable.

### 3.2. A reference standard for kinetic amyloid fibrillation assays

#### 3.2.1. Optimization of insulin kinetic fibrillation assay conditions

The amyloid fibrillation of insulin was evaluated at varying buffer conditions and pH. Insulin fibrillation occurred at different rates across a broad pH range with varying salts (**Fig. 1**). The presence of a single 3 mm glass sphere per well accelerated the formation of amyloid material. Serial dilution of the amyloid material obtained at the end-point of the fibrillation kinetics (**Fig. 1**) showed a monotonic dependence of ThT fluorescence on the concentration of amyloid material across up to two orders of magnitude, converging to a similar low-fluorescence plateau of about 100 relative fluorescence units (R.F.U.) (**Fig. 2**).

**Figure 1.**
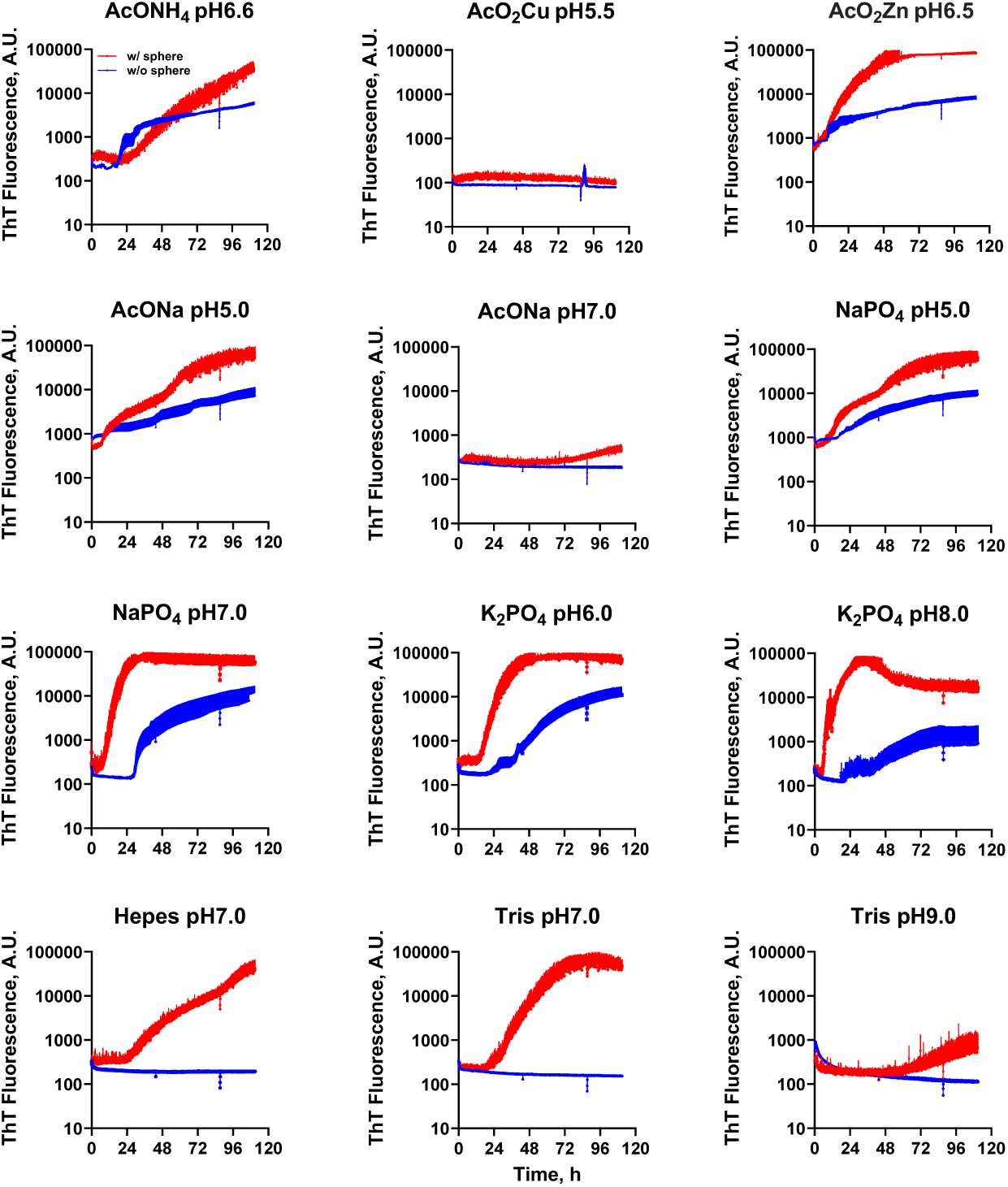
Kinetic amyloid fibrillation assay of insulin. Aspart insulin (50 µM) was incubated in the indicated buffers (50 mM) and assayed for fibrillation by monitoring ThT (30 µM) fluorescence at 37 °C, as described in the *Experimental Section*, using the H1 Synergy plate reader. Red = with one glass sphere (3 mm)/well; blue = without spheres. Curves are the mean ± standard deviation of triplicate wells within a single plate.

**Figure 2.**
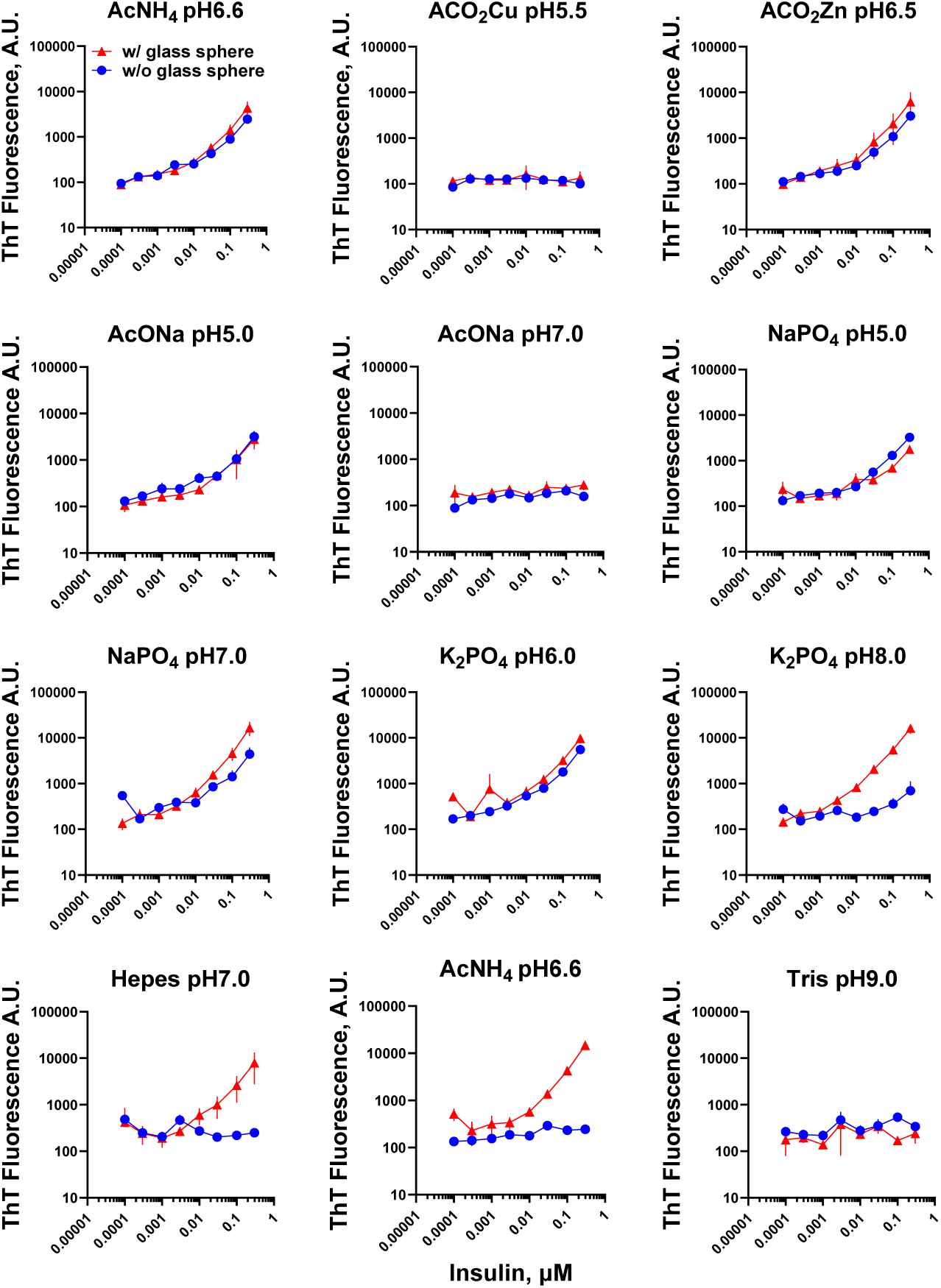
Thioflavin T response to serial dilution of insulin amyloid material. Aspart insulin (50 µM) was incubated in the indicated buffers (50 mM) and assayed for fibrillation by monitoring ThT (30 µM) fluorescence at 37 °C as described in Fig. 1. After the kinetic fibrillation assay, serial dilution of the samples was conducted with their respective fibrillation assay buffer indicated in each panel, in the presence of 30 µM ThT, and the end-point fluorescence measurements were performed in the BioTek Synergy H1 plate reader as indicated in the *Experimental Section*, using the H1 Synergy plate reader. Points are the mean ± standard deviation of triplicate wells on a single plate.

The end-point of the fibrillation assays was evaluated by transmission electron microscopy (TEM), which revealed distinct morphologies under each assay condition (**Fig. 3**). This morphological heterogeneity indicates that insulin can populate a range of aggregated states, from amorphous material to well-defined fibrils, depending on the solution composition. Because this work aimed to select a condition favouring the reproducible formation of uniform fibrils, we selected sodium phosphate buffer pH 7.0 for subsequent experiments: it yielded long, thin, well-separated fibrils, a sigmoidal kinetic profile without an appreciable post-plateau decay, and the most consistent end-point signal among the conditions tested.

**Figure 3.**
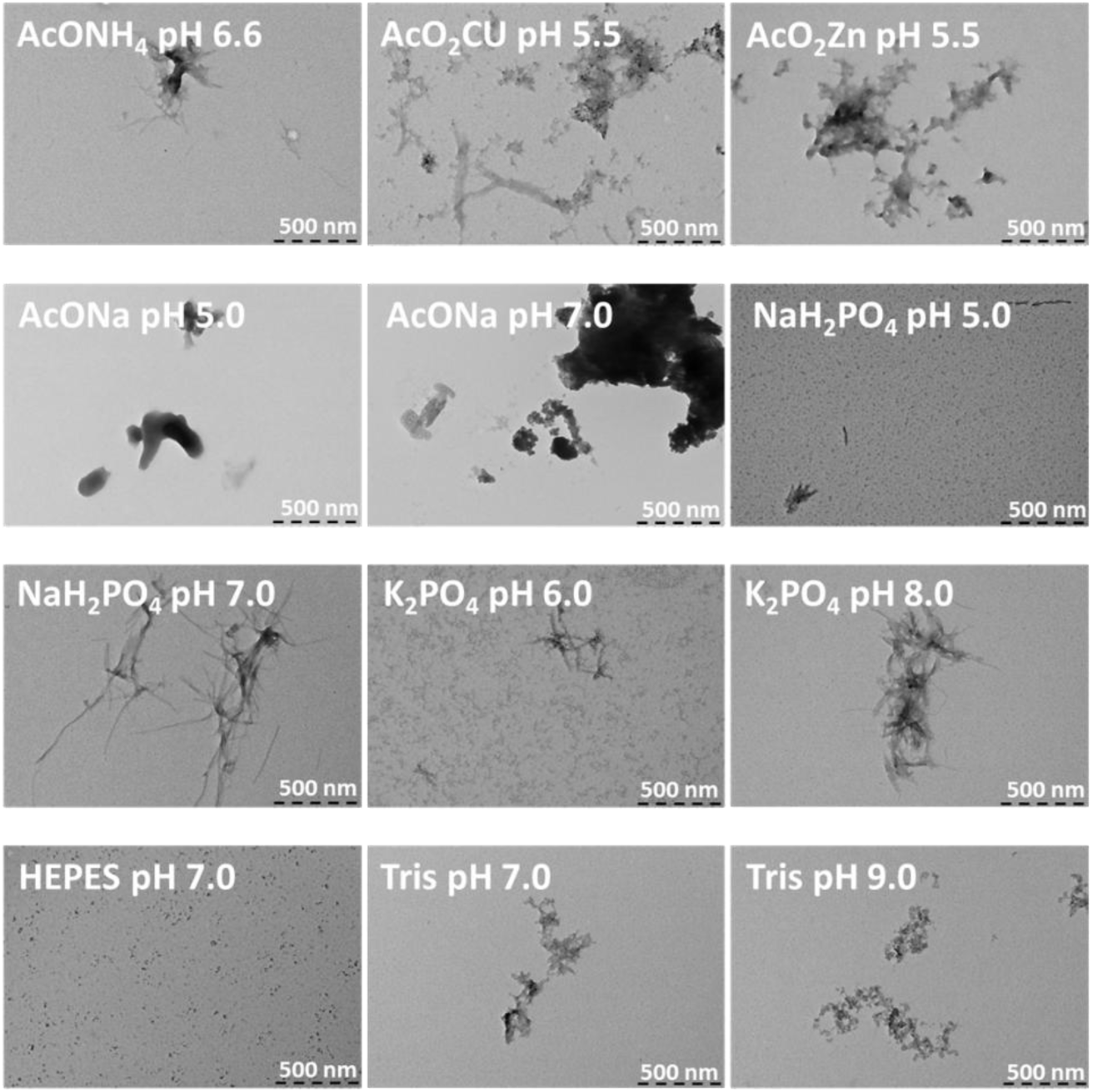
Morphology of material from kinetic fibrillation assay of insulin. Aspart insulin (50 µM) was incubated in the indicated buffers (50 mM) and assayed for fibrillation by monitoring ThT (30 µM) fluorescence at 37 °C as described in the *Experimental Section*. Grids were prepared with material from the fibrillation assay performed in the presence of a glass sphere, on copper grids (300 mesh) covered with Formvar film (Electron Microscopy Science, USA), negatively stained with 2 % uranyl acetate, and observed in Hitachi HT 7800 at 30,000×. Bars = 500 nm.

The insulin drug product could, in principle, form high-molecular-weight particles after first use, which might interfere with the fibrillation assay. To test this hypothesis, freshly opened insulin and 6-month in-use insulin (about 8 withdrawn / month; stored at 4-8°C) were tested for the fibrillation assay simultaneously. No major difference in kinetic profile was observed between the freshly opened and the 6-month in-use insulin, both for assays conducted in the absence (**Fig. 4A**) or in the presence (**Fig. 4B**) of glass spheres. These data indicate that the insulin drug product remains suitable for fibrillation assays for at least 6 months of in-use storage under the conditions described in the Experimental Section.

**Figure 4.**
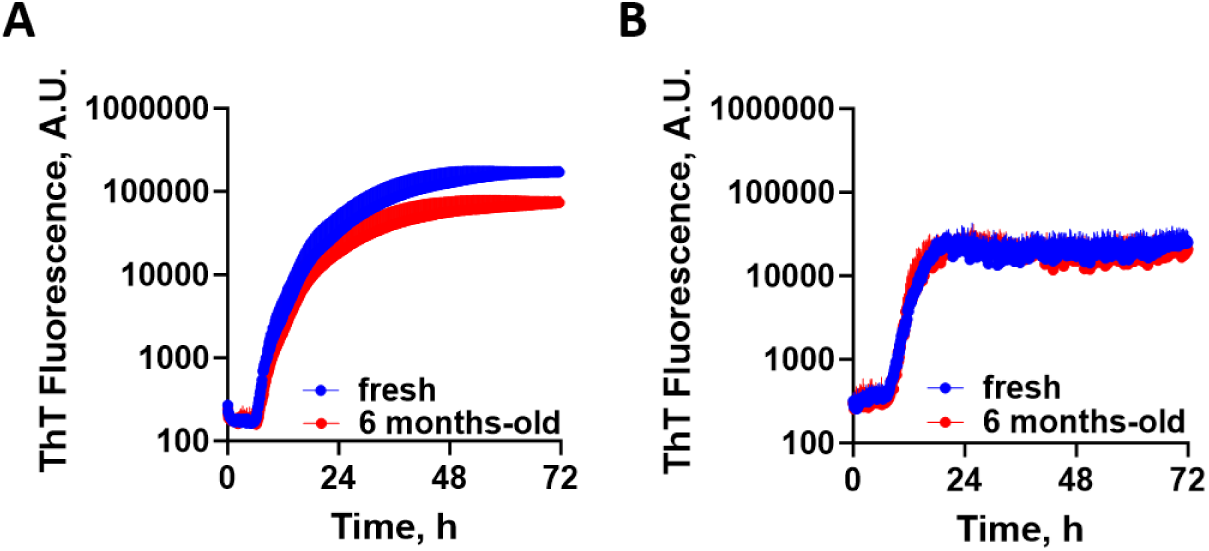
In-use time dependence of insulin on fibrillation assay. Aspart insulin (50 µM) was incubated in the presence of 50 mM NaH_2_PO_4_ pH 7.0, without (A) or with (B) one glass sphere (3 mm) per well, and assayed for fibrillation by monitoring ThT (30 µM) fluorescence at 37 °C as described in the *Experimental Section*, in a CLARIOstar Plus plate reader. Blue = recently opened insulin; Red = 6-month-in-use insulin. Curves are the average and standard deviation of triplicate wells.

#### 3.2.2. Optimization of α-synuclein kinetic fibrillation assay conditions

α-synuclein amyloid fibrillation was evaluated at varying chemical conditions of buffer and pH. Fibrillation occurs at different rates across a broad pH range with varying salts (**Fig. 5**). As observed for insulin (**Fig. 1**), no significant increase in ThT fluorescence was detected in the presence of copper salt. This observation is compatible with either inhibition of fibrillation by the ion or quenching of the ThT signal, and the two possibilities cannot be distinguished from the fluorescence data alone. Assays performed in the presence of a single glass sphere (3 mm) per well accelerated the fibrillation kinetics.

**Figure 5.**
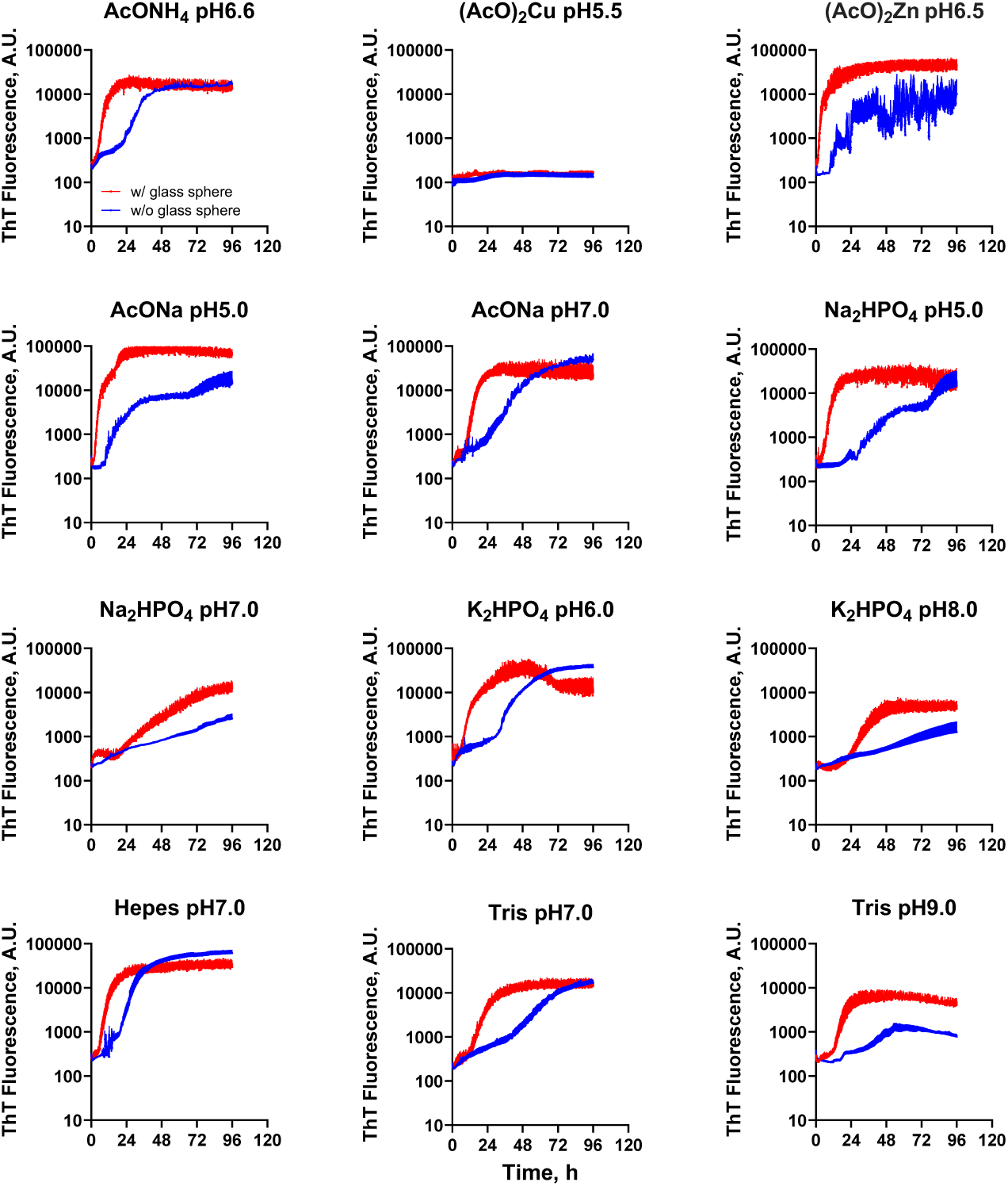
Kinetic amyloid fibrillation assay of α-synuclein. α-synuclein (50 µM) was incubated in the indicated buffers (50 mM) and assayed for fibrillation by monitoring ThT (30 µM) fluorescence at 37 °C as described in the *Experimental Section* using the H1 Synergy plate reader. Red = with one glass sphere (3 mm)/ well; blue = without spheres. Curves are the mean ± standard deviation of triplicate wells.

The end-point of the α-synuclein fibrillation assays was evaluated by transmission electron microscopy (TEM), which revealed morphological variability under each assay condition (**Fig. 6**), and one condition (acetate pH 6.6) in which no amyloid fibrils were detected after surveying most of the TEM grid, despite a positive ThT signal in solution. The morphologic variability observed with α-synuclein fibrillated under varying conditions may be related to the polymorphic propensity of this protein.

**Figure 6.**
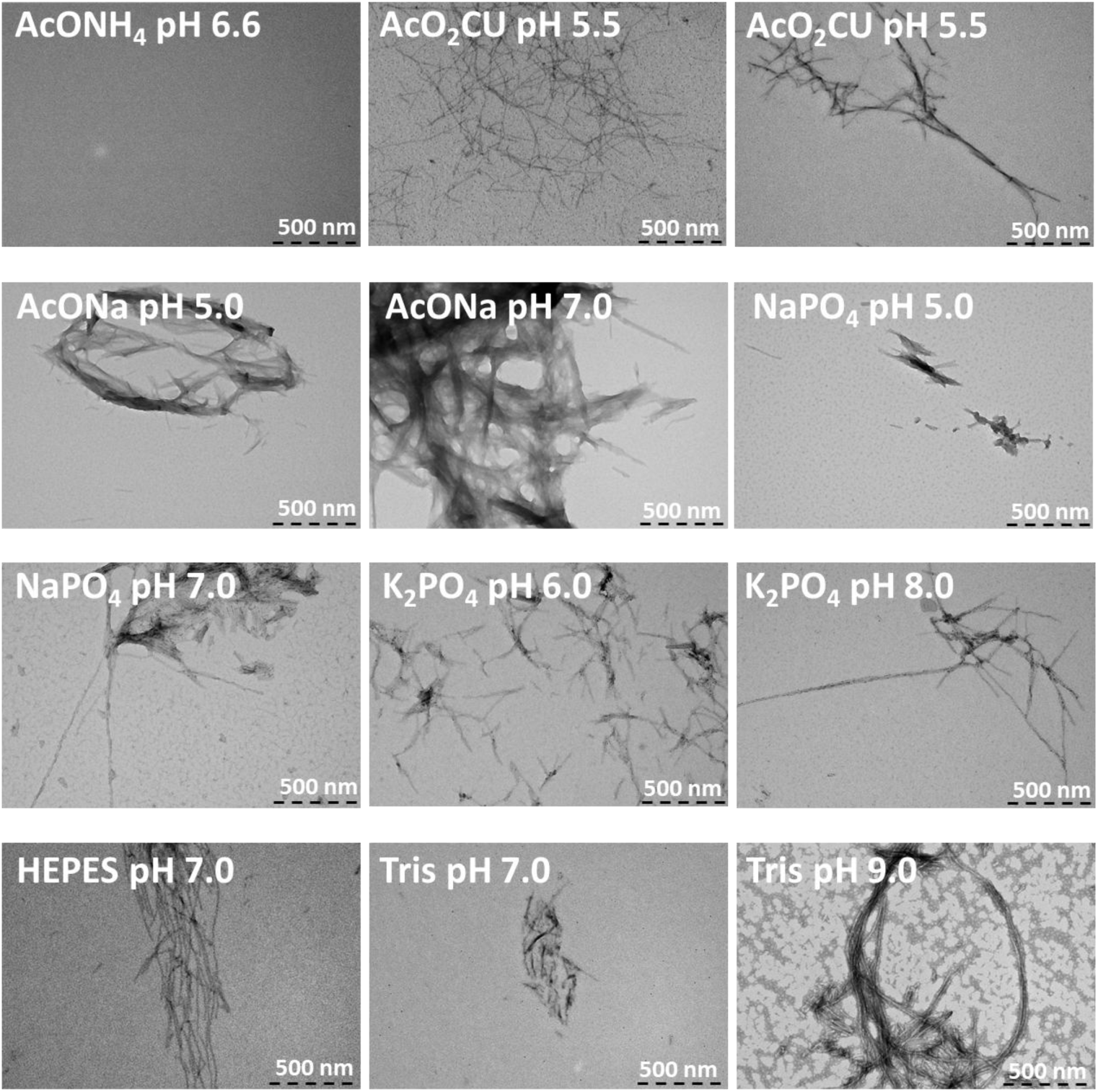
Morphology of material from kinetic fibrillation assay of α-synuclein. α-synuclein (50 µM) was incubated in the indicated buffers (50 mM) and assayed for fibrillation by monitoring ThT (30 µM) fluorescence at 37 °C in an H1 Synergy plate reader as described in the experimental section. Grids were prepared with material from the fibrillation assay performed in the presence of a glass sphere, on copper grids (300 mesh) covered with Formvar film (Electron Microscopy Science, USA), negatively stained with uranyl acetate 2 %, and observed in Hitachi HT 7800 at 30,000×. Bars = 500 nm.

#### 3.2.3. Instrument effect on kinetic amyloid fibrillation assay

The outcome of a fibrillation assay may vary with instrument configuration (monochromator versus filter optics, agitation mode, detector sensitivity, gain), ThT concentration, and plate supplier, format and material, among other variables. To test this, the fibrillation assay optimised here was run on instruments from two manufacturers, with dissimilar constructions including mechanics, optics, and electronics. Three well-known amyloidogenic proteins were tested for fibrillation kinetics: insulin, α-synuclein, and amylin. The three proteins showed similar but not identical kinetic profiles on the two instruments, and all were accelerated by the presence of a glass sphere (**Fig. 7**). The resulting material was found to be fibrillar in nature, and thus amyloid (**Fig. 8**). The variability observed between instruments supports the need for an in-run fibrillation reference for intra- and inter-assay control. Because highly standardized, pharmaceutical-grade insulin is available worldwide, these results support the use of insulin fibrillation as a positive control and in-run reference, assayed in parallel with the amyloid protein of interest.

**Figure 7.**
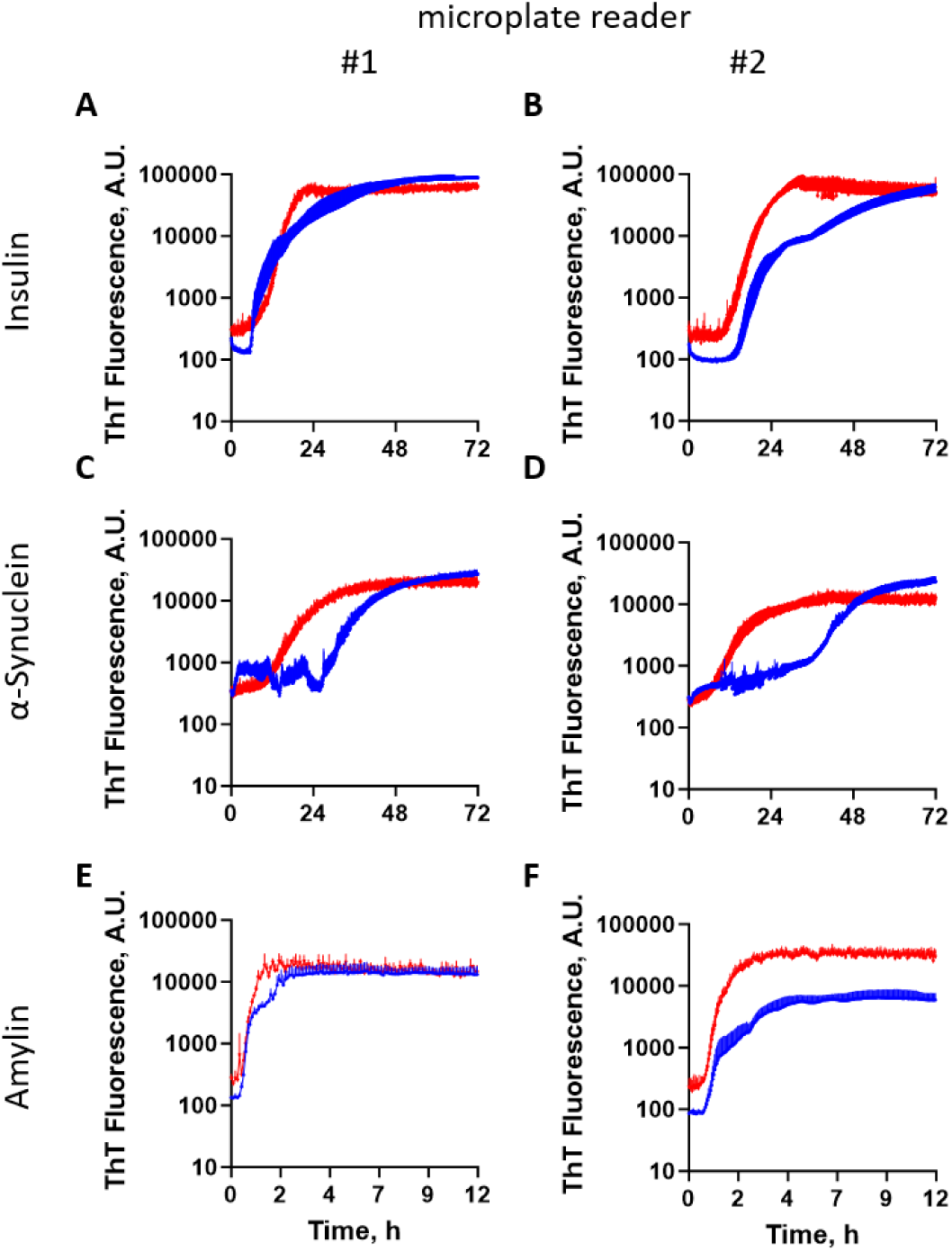
Kinetic amyloid fibrillation of aspart insulin, α-synuclein, and amylin measured using two instruments. Proteins (50 µM) were incubated in 50 mM sodium phosphate (aspart insulin and amylin) or sodium acetate (α-synuclein) at pH 7.0 and assayed for fibrillation by monitoring ThT (30 µM) fluorescence at 37 °C in two different instruments (H1 Synergy, **A, C, E**; CLARIOstar Plus, **B, D, F**) using parameters as described in the experimental section. Red curves indicate samples containing one glass sphere (3 mm) per well; blue curves are samples assayed in the absence of spheres. Curves show the mean and standard deviation of triplicate measurements. All assays were conducted in the same multiwell plate for each instrument.

**Figure 8.**
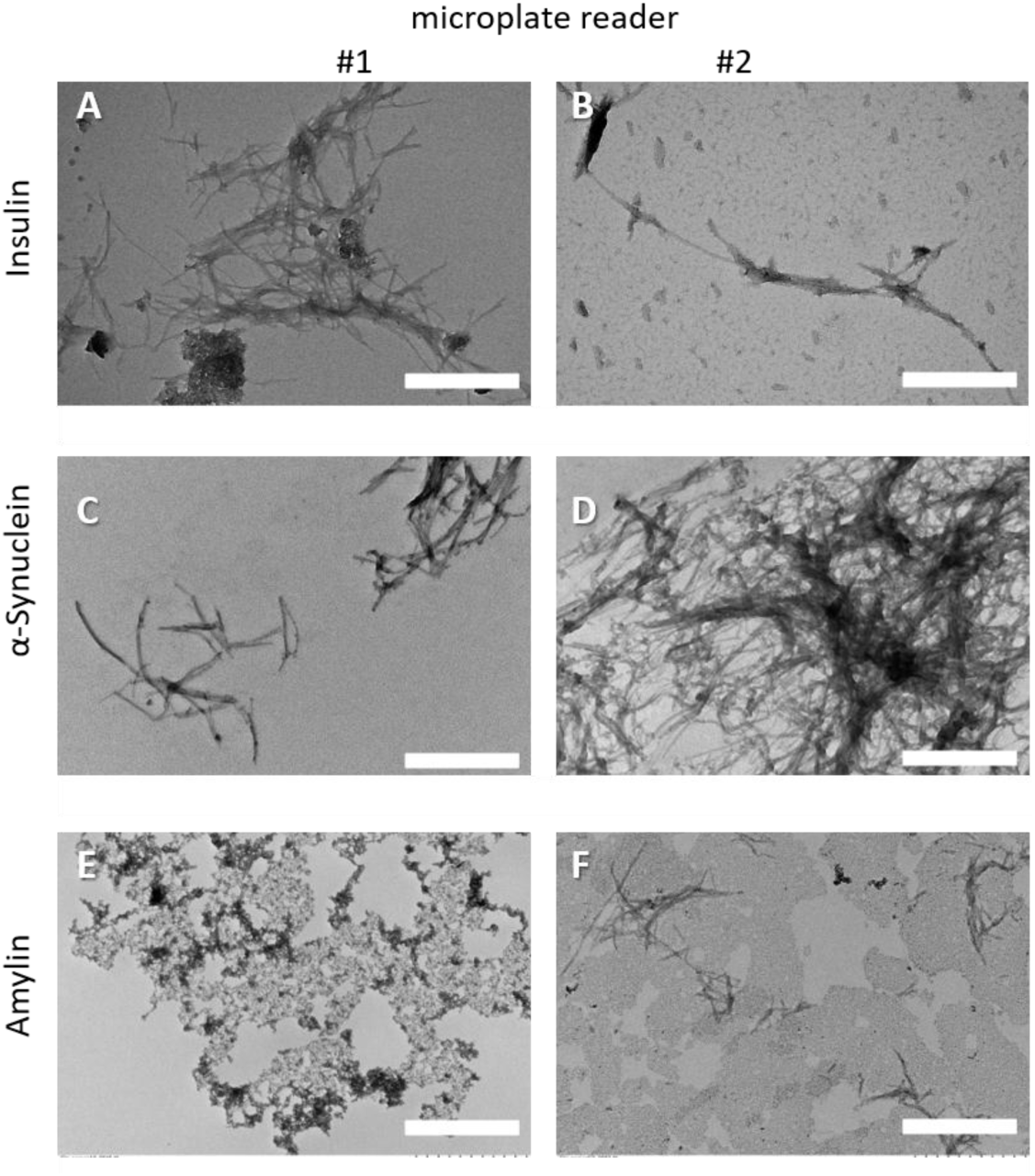
Morphological characterization of the material from kinetic fibrillation assay of insulin, α-synuclein, and amylin. Proteins (50 µM) were incubated in 50 mM sodium phosphate (aspart insulin and amylin) or sodium acetate (α-synuclein) pH 7.0 and assayed for fibrillation by monitoring ThT (30 µM) fluorescence at 37 °C in two different instruments (H1 Synergy, **A, C, E**; CLARIOstar Plus, **B, D, F**) using parameters as described in the experimental section, and TEM grids were prepared after the fibrillation assay. Bars = 500 nm.

### 3.3. A reference standard for amyloid material in bulk

#### 3.3.1. Screening for optimum insulin amyloid fibrils

The need for a reference standard to be run in parallel during kinetic amyloid fibrillation assays could be solved by using worldwide available pharmaceutical-grade insulin as a reference. However, it is also necessary to have a method for the production of amyloid standard in bulk for general purposes. Again, we tested the possibility of using insulin as the material for these two requirements.

Insulin was incubated either in phosphate buffer pH 7.0 or saline, both with continuous mixing or quiescent. Assays performed under continuous mixing produced an increase in ThT fluorescence consistent with the fibrillar material observed by TEM (**Fig. 9**), accompanied by depletion of the native insulin population and the appearance of species of much larger hydrodynamic radius by DLS (**Fig. 10**). Under quiescent conditions, no ThT-responsive material was formed; TEM showed amorphous aggregates (**Fig. 9**), consistent with the large, polydisperse species detected by DLS (**Fig. 10**).

**Figure 9.**
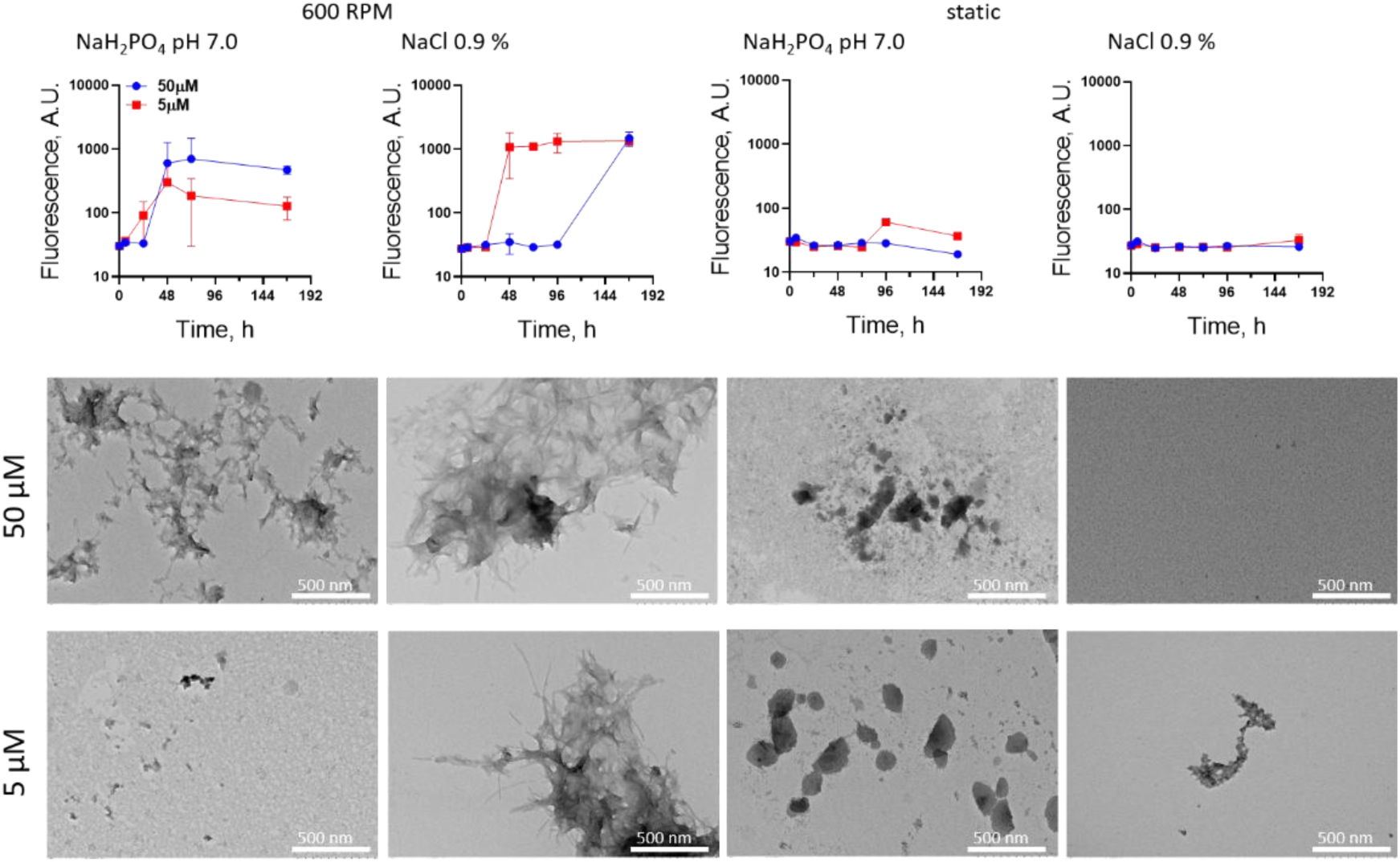
Insulin amyloid production in bulk. Aspart insulin (50 µM or 5 µM) was incubated in low-binding polypropylene tubes (1.5 mL nominal capacity) at 37 °C at 600 RPM or static (quiescent), in either 50 mM NaH_2_PO_4_ pH 7.0 or NaCl 0.9 % for varying time intervals and evaluated for ThT binding (30 µM) at 25 °C in a 96-well microplate, in triplicate. At the endpoint (168 h), TEM grids were prepared with negative staining for morphological evaluation by TEM (magnification 30,000 x; bars = 500 nm).

**Figure 10.**
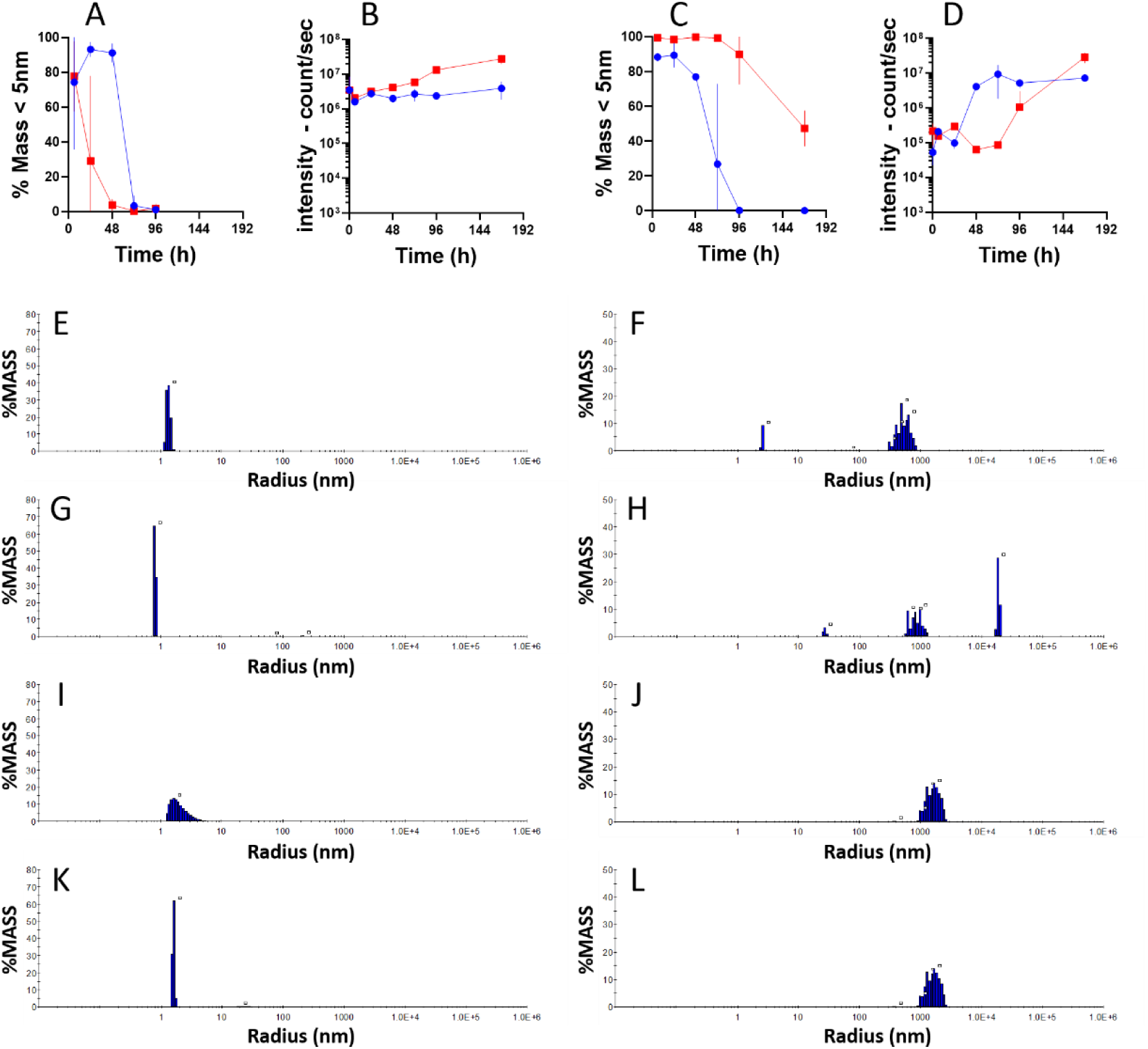
Analysis of insulin particle size in solution by dynamic light scattering (DLS). Aspart insulin (50 µM, blue; 5 µM, red) in either sodium phosphate buffer (NaH_2_PO_4_, 50 mM pH 7.0; **A** and **B**) and saline (0.9% NaCl; **C** and **D**) was incubated at a constant temperature (37°C) and agitation (600 rpm) and monitored for particle size distribution, as an increase in total scattering intensity **(A, B)** and a decrease in the relative amount of native insulin (particles smaller than 5 nm) **(C, D)**. Particle population estimation by autocorrelation function was measured at baseline **(E, G, I, K)** and after 96 hours **(F, H, J)** or 168 hours **(L)** of incubation in sodium phosphate (**E, F, G, H**) or saline (**I, J, K, L**); Insulin 50 µM (**E, F, K, L**) and 5 µM (**G, H, I, J**).

#### 3.3.2. Secondary structure of resulting material from amyloid fibrillation assays

The material from the bulk amyloid fibrillation assays was evaluated for changes in secondary structure. Under agitation at 600 rpm, insulin converted from an α-helix-rich to a β-sheet-rich conformation in both phosphate and saline, and the transition was faster at 5 µM than at 50 µM (**Fig. 11**). In contrast, quiescent samples did not acquire β-sheet-rich structure, in agreement with their lack of ThT response (**Fig. 12**). Taken together, these data indicate that incubation of insulin in saline under agitation at 37 °C yields β-sheet-rich amyloid material at both 5 and 50 µM. The inverse concentration dependence observed here is consistent with a requirement for dissociation of insulin hexamers and dimers into monomers before conversion, a step that is favored at lower total protein concentration; an inverse dependence of insulin fibrillation rate on concentration has been reported at neutral pH and attributed to self-association into aggregation-resistant oligomers.

**Figure 11.**
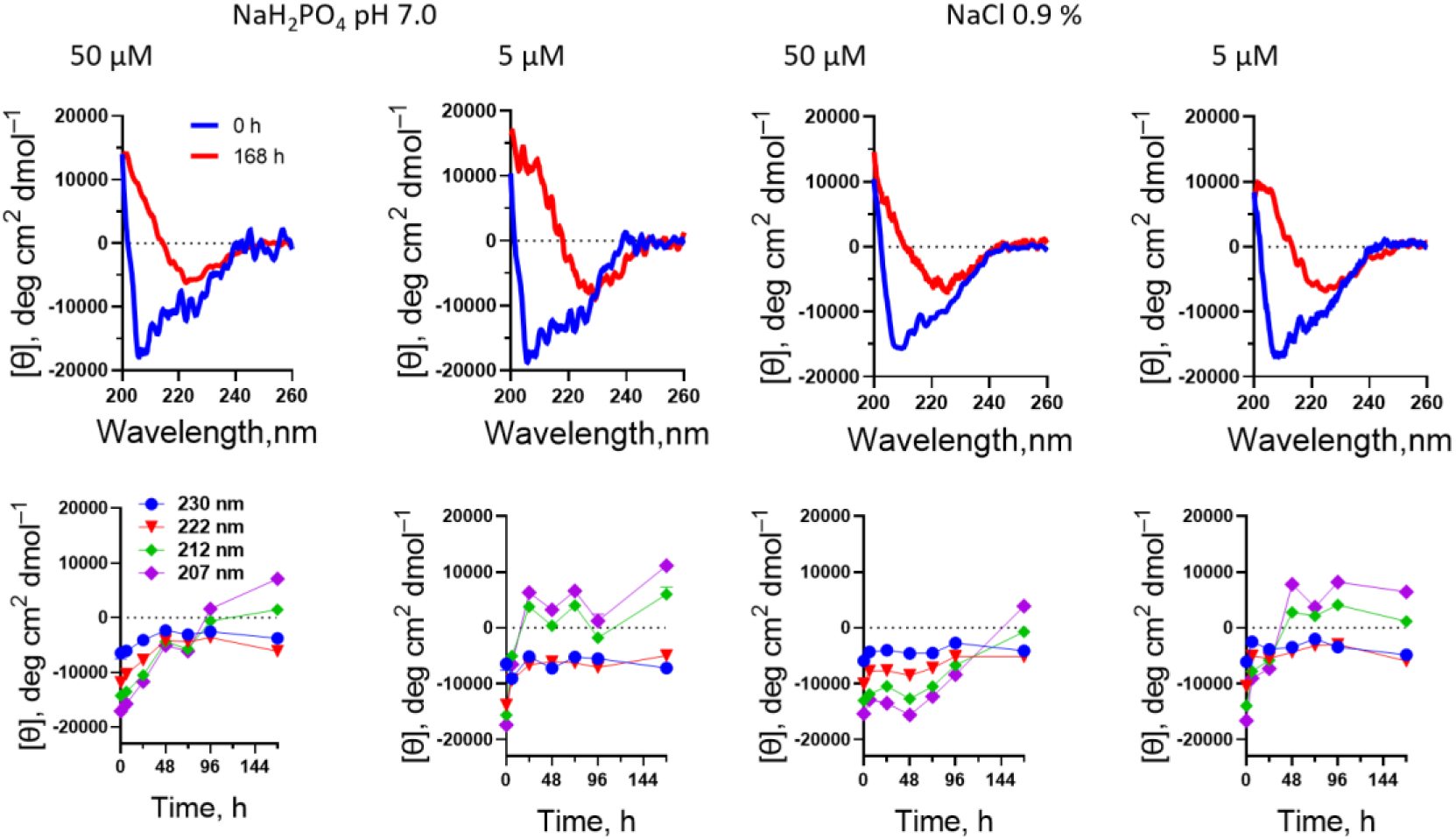
Secondary structure changes during amyloid fibrillation assay under agitation. Aspart insulin was incubated at 37 °C under **continuous mixing at 600 RPM** in either 50 mM NaH_2_PO_4_ pH 7.0 or NaCl 0.9 % for varying time intervals and evaluated for secondary structure changes in a Jasco J-1500 spectropolarimeter at 25 °C as described in the *Experimental Section.*.

**Figure 12.**
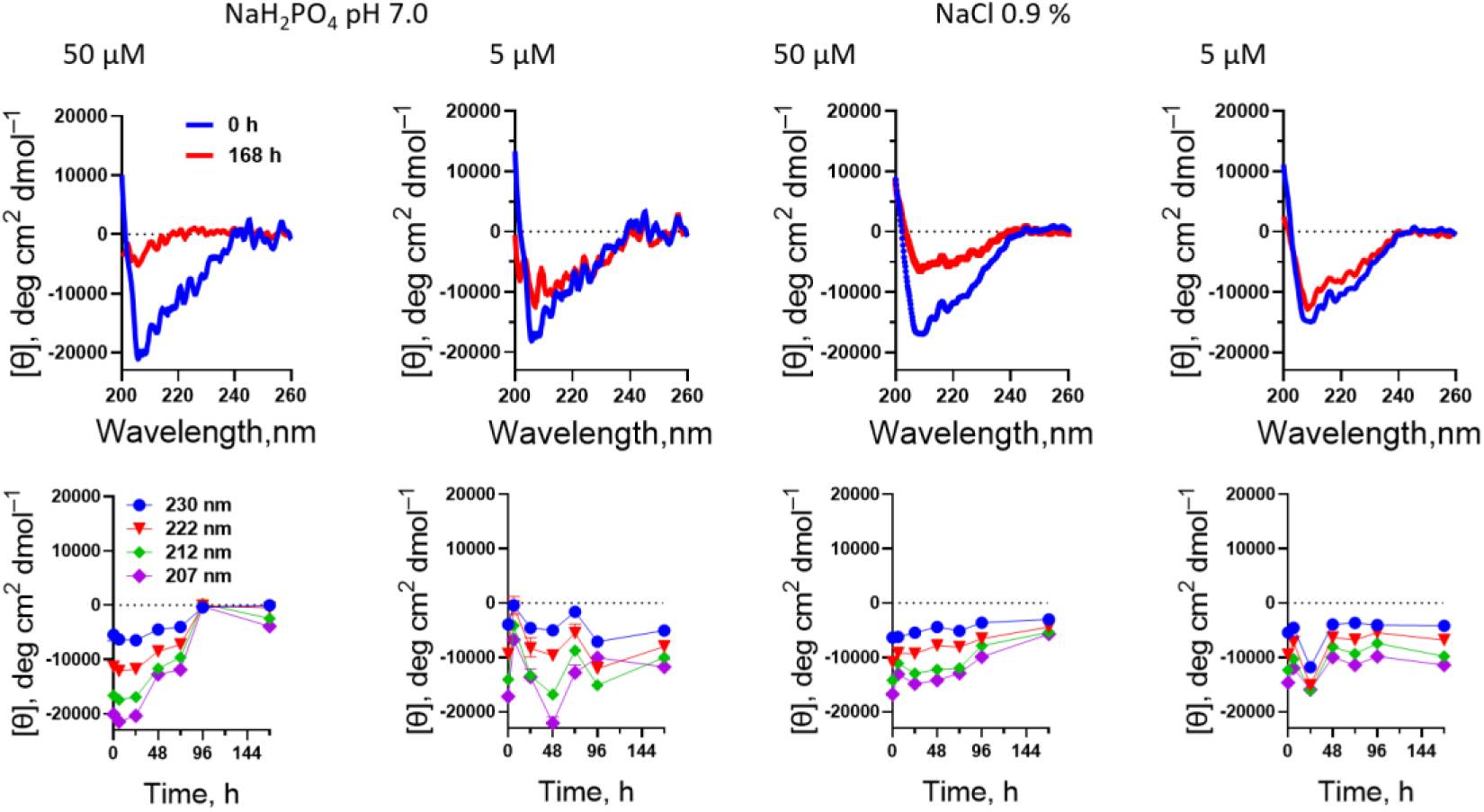
Secondary structure changes during quiescent amyloid fibrillation assay. Aspart insulin was left quiescent (**without agitation)** at 37 °C in either 50 mM NaH_2_PO_4_ pH 7.0 or NaCl 0.9 % for varying time intervals and evaluated for secondary structure changes in a Jasco J-1500 spectropolarimeter at 25 °C as described in the *Experimental Section.* The increased noise reflects the high salt concentration of the sample.

Collectively, these data demonstrate the potential of using the highly standardized polypeptide insulin as a reference standard for amyloid assays, both for kinetic assays and in bulk for general purposes.

## 4. Discussion

Amyloid research and the clinical screening of amyloidopathies constitute a field more than a century old that continues to grow. Considering amyloid material in the context of bioanalysis, the field would benefit from further standardisation^31^. Although several bioanalytical methods have available reference materials such as NIST (National Institute of Standards and Technology) Standard Reference Materials ([NIST SRMs](https://www.nist.gov/mml/bbd/standards-bioeconomy/nist-standards-products/reference-materials)), there is no highly standardized amyloid material available worldwide for the evaluation of instrument performance and for intra- and interlaboratory comparability assays.

While a “*pure gold standard*” might be unattainable ^67^, a reference standard for amyloid fibrillation assays could increase the analytical confidence of methods. In this work, we exploited the high purity, batch-to-batch standardization, and worldwide availability of insulin product as a candidate reference material for amyloid assays. We demonstrated that insulin can be used for multiple purposes:

1. as a positive and reference control in a kinetic, real-time fibrillation assay in multi-well plates (**Fig. 7**);
2. as reference amyloid material produced on demand in bulk in polypropylene tubes requiring only continuous agitation (**Fig. 9**).

The SAA has gained attention as a diagnostic tool for amyloidosis in biological specimens from patients with CJD or Parkinson’s disease (PD) and Dementia with Lewy Bodies (DLB) (recently renamed to Neuronal Synuclein Diseases), although not yet cleared by the FDA. According to the *National Institute on Aging and the Alzheimer’s Association* (NIA-AA) Draft *Revised Clinical Criteria for Alzheimer’s Disease* (2023), the αSyn-SAA for AD copathology requires additional development in order to decrease the number of false results (either positive, negative, or inconclusive). The use of a robust and internationally accessible analytical standard for amyloid fibrillation as a control in SAA may mitigate these false results.

The *World Health Organization* (WHO) has sponsored the preparation of a candidate Reference material for *In Vitro* assays of CJD specimens (WHO/BS/03.1965 Rev.1, all four homozygous for methionine at codon 129 of the prion-protein-encoding PRNP gene) ^37^, based on 10% w/v homogenates of brain from one normal human, two sporadic cases of CJD, and one case of vCJD, tested by six independent labs by Western blot with some variability. However, the use of post-mortem specimens as reference material for amyloidosis may pose ethical, safety, and reproducibility concerns. Moreover, there are serious biohazard risks associated with the use of prion material ^68,69^. Moreover, the use of either “normal” brain (not infected) homogenate protein ^70^ or homologous PrP^C^ (normal conformation) substrate for SAA offers disadvantages, since both may generate biohazard material.

The use of insulin as a reference standard for SAA offers several advantages over biological specimens from individuals with a confirmed diagnosis, including ethical considerations, chemical and physical stability, low cost, and worldwide accessibility. Also, it decreases the risk of degradation, occupational exposure, and contamination ^68^ during reference sample preparation, storage, distribution, and handling. Insulin is well-standardized by the International Pharmacopeia, is listed as an essential medicine by the WHO, and belongs to the WHO International Biological Reference Preparations ^71^ (WHO/BS 86.1524 for human insulin crystals). Insulin products from different manufacturers show closely similar composition, primary sequence, and three-dimensional structure ^56,57^, and no evidence for amyloid aggregation within the expiration date ^60^, in addition to broad temperature range stability ^59^. These characteristics favor the use of pharmaceutical-grade insulin product as a potential global reference material for amyloid assays. Commissioning an interlaboratory validation study would be desirable to provide further strength to this study.

The concern about reproducibility is far from new. As Karl Popper observed, “non-reproducible single occurrences are of no significance to science” ^72^. Archibald Leman Cochrane similarly argued that screening procedures should be evaluated for cost-effectiveness wherever evidence of effect exists ^73^. For amyloid assays, a robust and accessible standard such as insulin would improve the comparability of results between laboratories and, in the case of SAA, support its acceptance as a validated diagnostic tool for the screening of amyloidopathies.

## Data Availability

All data generated and/or analyzed during the current study are available from the corresponding author on reasonable request.

## Acknowledgments

We would like to thank the Centro Nacional de Biologia Estrutural e Bioimagem (CENABIO, UFRJ) for access to the microscopy facility, and the Lab. Molecular Structural Biology (LABIME-UFRJ) for access to their plate reader. We would like to acknowledge the Ministério da Ciência, Tecnologia e Inovação (MCTI), the Financiadora de Estudos e Projetos (Brazilian Funding Authority for Studies and Projects, FINEP; Grant # Convênio: 01.11.0100.00), the Centro Nacional de Biologia Estrutural e Bioimagem (CENABIO), and the National Institute of Science and Technology (INCT) for Structural Biology and Bioimaging / INCT-CNPq Program for support.

## Author List

Fernando de Sá Ribeiro – – João Gabriel da Cruz e Silva - -Luís Maurício T. R. Lima – -

## Author Contributions

**Fernando de Sá Ribeiro** -Data curation; Formal analysis; Investigation; Methodology; Visualization; Writing -review & editing.

**João Gabriel da Cruz e Silva** -Data curation; Formal analysis; Investigation; Methodology; Visualization; Writing -review & editing.

**Luís Maurício T. R. Lima** -Conceptualization; Data curation; Formal analysis; Funding acquisition; Investigation; Methodology; Project administration; Supervision; Validation; Visualization; Roles/Writing -original draft; Writing -review & editing.

## Abbreviation

RT-QuIC: real-time quaking-induced conversion
PMCA: protein misfolding cyclic amplification
SAA: seed amplification assay
ThT: thioflavin T
R.F.U.: relative fluorescence units

