## Supporting Material for "Insulin as a reference standard for amyloid fibrillation assays"

***Corresponding author:**
- Luís Maurício T. R. Lima - Laboratório de Biotecnologia Farmacêutica – pbiotech, Faculdade de Farmácia, Universidade Federal do Rio de Janeiro, Rio de Janeiro, RJ, 21941-902, Brazil. Mauricio@farmacia.ufrj.br , LuisMauricioLima@gmail.com


**Running title:** An amyloid reference standard

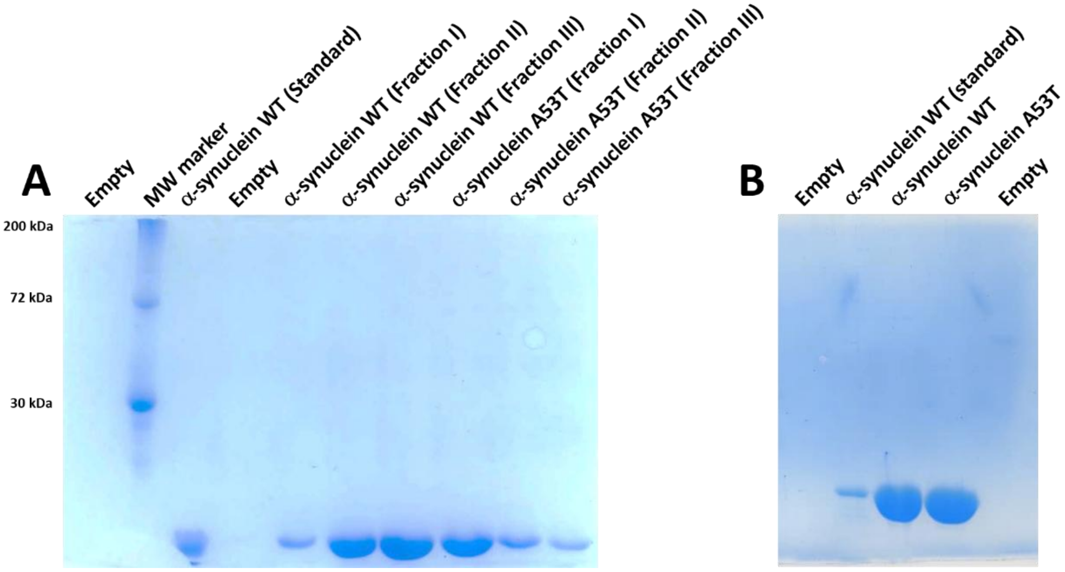


**Figure S1. SDS-PAGE (15%) analysis of α-synuclein samples. (A)** Lyophilized α-synuclein reference sample and fractions collected after ion-exchange chromatography. Three WT α-synuclein fractions and three A53T α-synuclein fractions are shown; lane identities are indicated above the gel. **(B)** Lyophilized α-synuclein reference sample and final WT and A53T α-synuclein preparations obtained after tangential-flow filtration. For the reference sample, 15 µL of the sample-buffer mixture was loaded in panel A and 5 µL in panel B, corresponding to 11.25 and 3.75 µg of α-synuclein, respectively.

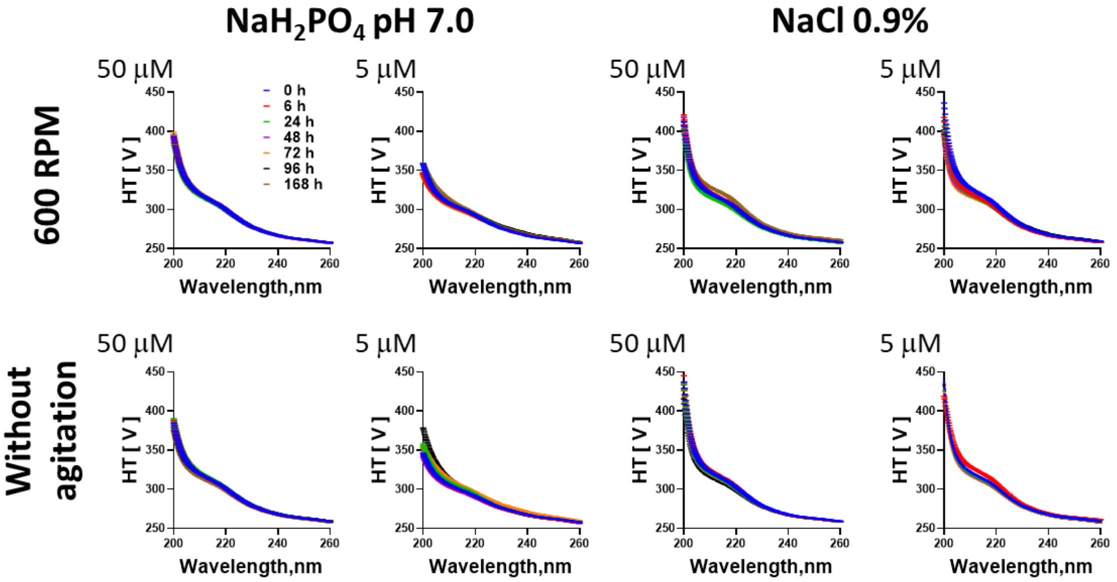


**Figure S2. HT voltage as a function of wavelength during insulin fibrillation.** Insulin aspart was incubated at 37 °C in either 50 mM sodium phosphate ($NaH_2PO_4$, pH 7.0) or 0.9% NaCl for the indicated time intervals, under continuous agitation at 600 rpm in a thermomixer or under quiescent conditions. HT voltage was recorded at 25 °C using a Jasco J-1500 spectropolarimeter with a 1-mm pathlength cuvette. Trace colors indicate the incubation times shown in the plot legends.

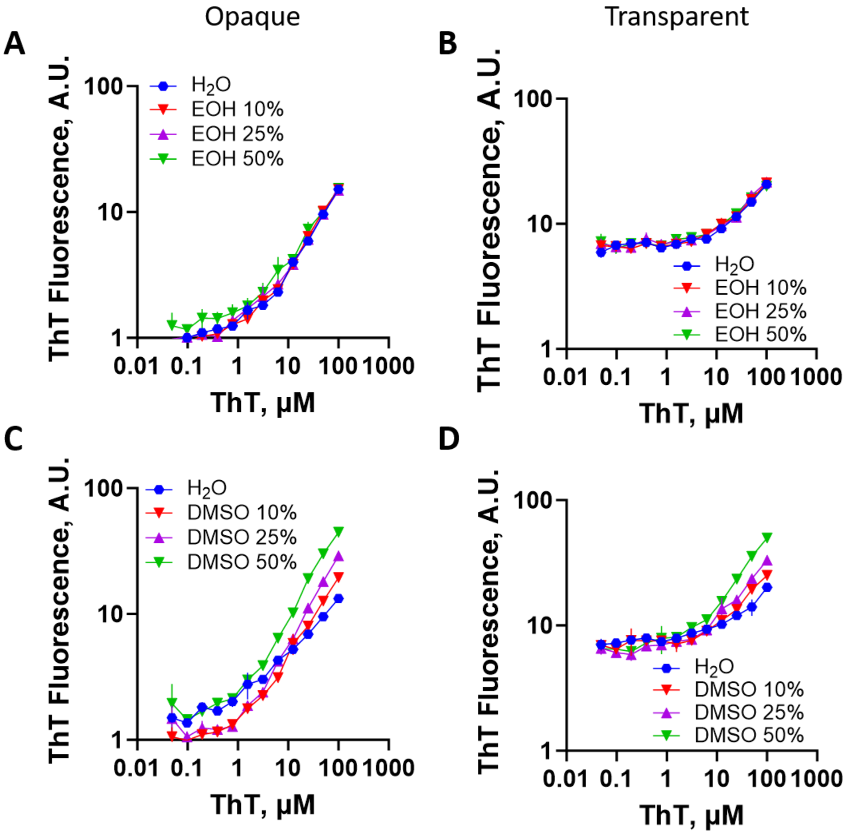


**Figure S3. Serial dilution of Thioflavin T.** Thioflavin T in the presence of varying concentrations of either ethanol (**A** and **B**) or DMSO (**C** and **D**), as indicated, was serially diluted in opaque (**A** and **C**) or transparent (**B** and **D**) 96-well plates, and end-point fluorescence measurements were performed in Biotek Synergy H1 plate reader as described in the *Experimental section*. End-point fluorescence values are shown as the mean ± SD of three technical replicate wells per condition on a single plate.
